# SIMBA: Sequence based prediction of protein binding affinity and mutation effects via interface memory

**DOI:** 10.64898/2026.11.27.769658

**Authors:** Harshit Singh, Rajeev Kumar Singh, Satya Pratik Srivastava, Pulkit Mehndiratta

## Abstract

Predicting protein-protein binding affinity from sequence information alone remains a significant challenge for large-scale affinity screening. While structure-based approaches generally achieve high accuracy, they are often difficult to scale when complex structural data is unavailable. Here, we introduce SIMBA: Sequence-Informed Model for Binding Affinity Prediction, which combines a frozen protein language model representation with fixed-size partner memory and a lightweight Pairformer, refining residue-memory interactions before energy regression. The model demonstrates consistent generalisation under strict splits, outperforms standard baselines, and improves on existing methods for predicting absolute affinity and mutation effects. Residue attributions highlight experimentally defined interface regions, supporting the conclusion that the model’s architecture captures partner-specific interaction signals from the sequence alone. Together, these results position fixed-size partner conditioning with pairwise refinement as an efficient sequence-based method for predicting partner-conditioned binding affinity.

## 1 Introduction

Protein-protein interactions (PPIs) regulate cellular signaling, recognition, transport, and macromolecular assembly (Guo and Yamaguchi, 2022). Quantitative prediction of PPI affinity is therefore relevant to therapeutic development and protein engineering, including antibody optimization, disruption of inhibitory interactions, and prioritization of sequence variants. Absolute binding free energy, referred to as Δ*G*, quantifies the binding strength of a complex, whereas the mutation-induced change in binding free energy is referred to as ΔΔ*G*. Because both quantities describe the same molecular interaction, they are formulated here using a shared energy function.

Many recent affinity predictors leverage three-dimensional structures, including graph neural networks and structure-conditioned transformers, to estimate affinity (Xie et al., 2025; Luo et al., 2023).However, their applicability is limited by the availability of reliable structures, the computational cost of large-scale structure prediction, and limited access to relevant data resources. Sequence-only models overcome these dependencies by eliminating the need for explicit structural information, but they must infer interaction-relevant features directly from sequence data without access to explicit interface geometry. Although such models can be competitive and robust to structural uncertainty (Liu et al., 2025), mechanisms for representing partner-specific interactions remain comparatively underexplored.

SIMBA addresses these gaps using frozen ESM-2 encoders (Lin et al., 2023), a learned fixed-size interface memory, and a lightweight Pairformer block adapted from the architecture introduced in AlphaFold 3 (Abramson et al., 2024). Cross-attention compresses the partner sequence into the memory, and the resulting memory slots are paired with self-chain residues to form a dense representation refined by row and column attention. The pooled representation is mapped to a scalar energy. The architecture uses no structure, pose, or distance-prediction module. Mutation effects are obtained by scoring the wildtype and mutant complexes with the same model and subtracting their predicted energies, ΔΔ*G* = *f*_*θ*_(mutant) *− f*_*θ*_(wildtype). The “interface memory” is not a persistent store and retrieves no previously observed complexes: it is a set of *M* = 24 latent slots rewritten from the partner sequence of every input, i.e. a per-input, fixed-size bottleneck on the partner.

We compare SIMBA with PPI-Graphomer (Xie et al., 2025) on absolute affinity, with reported predictors on AbDesign (Janusz et al., 2025), and with MINT (Ullanat et al., 2026) under a deterministic SKEMPI protocol. Partner conditioning and Pairformer refinement are assessed on a combined general-PPI pool (7,247 measurements, 541 complexes) under random-complex, sequence-similarity, and cold-target splits, with further controls on chain order, gating, two-pass ΔΔ*G* scoring, and backbone and head contributions.

## 2 Related Work

### Structure-based mutation-effect and affinity prediction

GeoPPI (Liu et al., 2021) and related graph-based methods represent protein complexes as three-dimensional graphs and predict ΔΔ*G* from learned structural features. PPI-Graphomer (Xie et al., 2025) and DSSA-PPI (Wu et al., 2026) incorporate transformer-style structure encoders; DSSA-PPI additionally combines structural and sequence embeddings through disentangled attention. StaB-ddG (Deng et al., 2025) decomposes predicted binding-energy changes into complex and partner-specific folding terms using an inverse-folding backbone. These approaches require a solved or predicted complex structure.

### Sequence-only mutation-effect prediction

ProtAttBA (Liu et al., 2025) combines frozen protein-language-model representations with a cross-attention regressor and demonstrates robustness to structural uncertainty. DSMBind (Jin et al., 2023) and Binding-DDG-predictor (Shan et al., 2022) are unsupervised or geometry-based antibody-binding predictors included as baselines in the AbDesign evaluation. AbDesign (Janusz et al., 2025) provides an identically assayed antibody CDR-H3 mutation benchmark rather than a new predictor. Its evaluation shows that several existing ΔΔ*G* models approach zero correlation (Janusz et al., 2025) under native zero-shot testing despite stronger results on their original distributions, motivating the leakage-resistant protocols used here. Recent work has addressed antibody-antigen affinity with chain-aware protein language modelling (Singh et al., 2026a), explainable affinity prediction by fine-tuning protein language models (Singh et al., 2026b), and active learning for antibody binding affinity (Krishna et al., 2026); SIMBA instead keeps the backbone frozen and models partner-specific interactions through a fixed-size memory.

### Protein language models

ESM-2 (Lin et al., 2023) serves as the primary frozen feature encoder in SIMBA, providing residue-level representations for both binding partners. MINT (Ullanat et al., 2026), pretrained on protein-protein interaction pairs, and AbLang2 (Olsen et al., 2024), a paired heavy/light-chain antibody language model, are evaluated as alternative frozen feature encoders.

## 3 Methods

### 3.1 Problem formulation

Let *A* denote the self-chain sequence group and *B* the partner-chain sequence group. The model estimates the absolute binding free energy Δ*G*(*A,B*) *∈* ℝ in kcal/mol, where more negative values indicate more favorable binding. For one or more mutations that transform *A* into *A*^*′*^, the mutation-induced affinity change is defined as

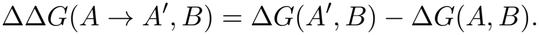

Multi-site and multi-chain substitutions are applied to the complete sequence before embedding; no residue-centered windows or explicit pairwise epistasis terms are used.

### 3.2 Architecture

Figure 1 demonstrates the shared absolute-affinity model and its two-pass application to mutation-effect prediction.

**Figure 1:**
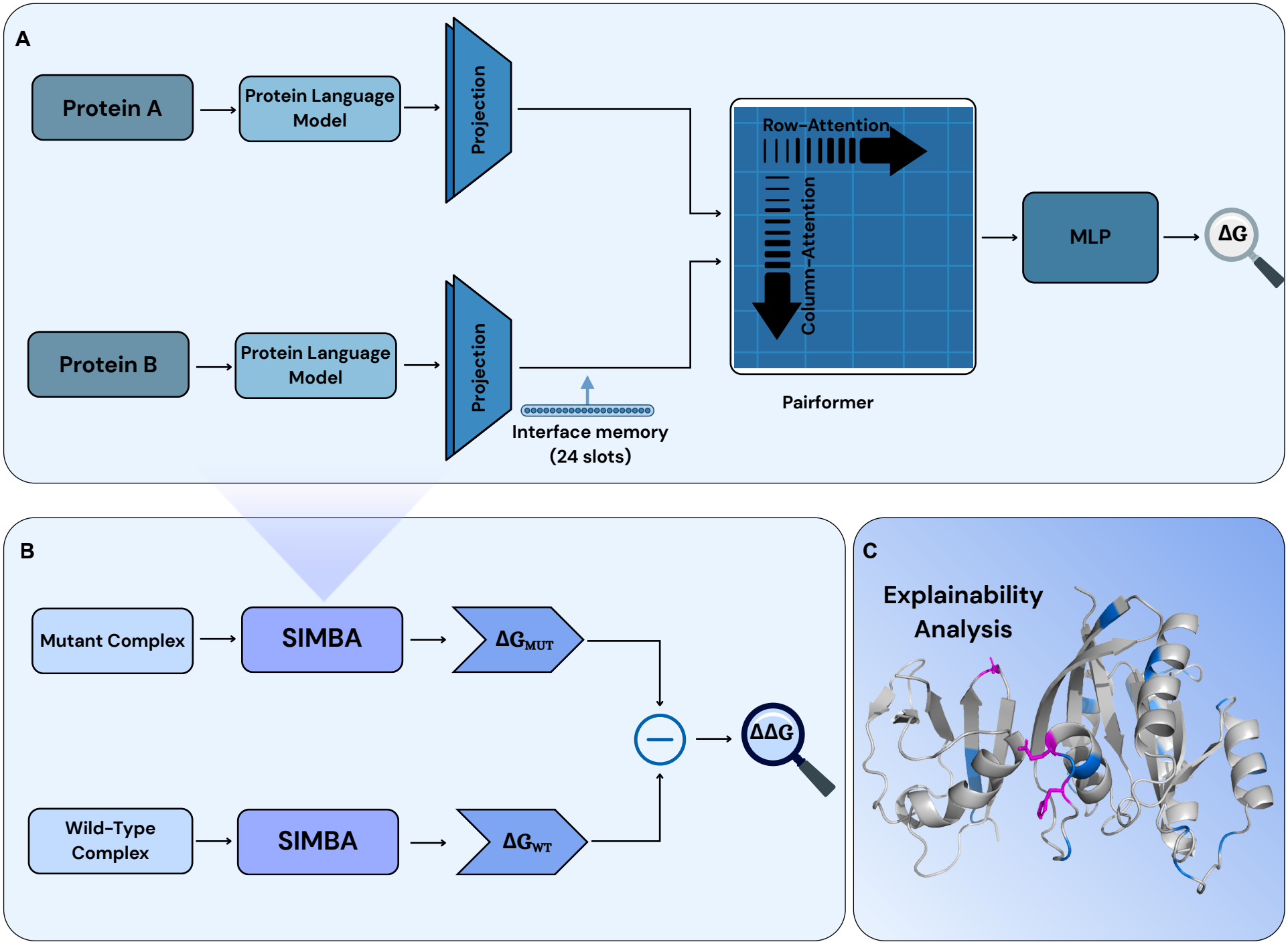
Overview of the SIMBA framework, illustrated for an antibody-antigen pair. (A) The two protein sequences are encoded by the shared frozen ESM-2-650M backbone and projected to *d*_model_ = 256. Cross-attention compresses the partner representation into a fixed-size interface memory containing 24 latent vectors. A gated Pairformer-lite row/column-attention block refines the self-token-memory representation before pooling and scalar Δ*G* prediction. (B) ΔΔ*G* is computed by applying the same model *f*_*θ*_ to the wildtype and mutant complexes and subtracting their predicted energies. (C) Residue-level attribution analysis is performed post hoc for model explanation; no structural coordinates are supplied during prediction.

Each chain group is encoded independently by the frozen ESM-2-650M model (Lin et al., 2023), yielding 1280-dimensional per-residue embeddings. A shared two-stage linear projection (1280 *→* 512 *→* 256) with an intervening ReLU maps both chains to *d*_model_ = 256.

#### Interface memory

The projected partner tokens partner_tokens 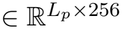 are compressed into *M* = 24 learned latent vectors by a single cross-attention operation, with the latent vectors as queries and partner tokens as keys and values (`GatedMemory.write`). The memory write itself is ungated. The memory is recomputed for each input and shares nothing across complexes beyond the learned slot initialisation and attention weights. The fixed-size representation makes the cost of subsequent operations independent of partner-sequence length.

#### Pairformer-lite refinement

Following the Pairformer terminology introduced in AlphaFold 3 (Abramson et al., 2024), the self chain’s tokens self_tokens 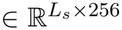 and the 24-slot memory are broadcast into a dense pairwise representation 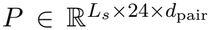 via a linear projection of each concatenated self-position/memory-slot pair. A `PairformerLayer` refines *P* using row attention across the 24 memory slots for each self position, followed by column attention across self positions for each memory slot. Both residual attention updates directly adapt Flamingo’s gated residual mechanism (Alayrac et al., 2022): a learned scalar, initialized so that the update begins as a no-op, is passed through tanh before scaling the update. The block omits triangle-multiplicative updates because the sequence-only input does not provide the geometric constraints required by such operations. The refined pair map is mean-pooled over both axes and projected to ℝ ^256^.

#### Prediction head

A three-layer MLP maps the pooled representation to a scalar Δ*G* estimate. An optional Epinet residual head (Osband et al., 2023) combines a trainable MLP and a frozen randomly initialized counterpart through a dot product with a resampled epistemic index *z*. The same *z* is used for wildtype and mutant calls in ΔΔ*G* prediction. The shared 650-million-parameter backbone remains frozen and is evaluated twice for each ΔΔ*G* prediction.

### 3.3 Mutation-effect scoring

Mutation effects are obtained by two applications of the absolute-affinity model (Jankauskaitė et al., 2019), 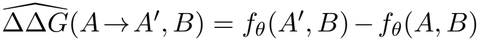 This formulation introduces no task-specific architecture, auxiliary zero-shot term, or explicit epistasis component. Multiple mutations are represented jointly in the substituted sequence supplied to the encoder.

Each benchmark was trained using a fresh instance of the same architecture and a loss defined directly on that benchmark’s target. Absolute-affinity experiments, including the Kastritis-lineage benchmark and the split-robustness ablation pool, minimized mean-squared error between a single *f*_*θ*_(*A, B*) evaluation and the observed Δ*G*. Mutation-effect experiments, including RDE-PPI, AbDesign, and the MINT-protocol split, minimized mean-squared error between 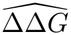 and the observed ΔΔ*G*, with gradients propagated through both energy evaluations. Thus, the controlled ΔΔ*G* benchmark comparisons reported below were obtained from models trained directly on mutation-effect labels rather than from models trained only on Δ*G* and subsequently applied by subtraction. The separate transfer experiment in Section 7 explicitly evaluates the latter zero-shot setting.

### 3.4 Training

Unless otherwise specified, models were optimized with AdamW (Loshchilov and Hutter, 2017) using a base learning rate of 10^*−*3^, weight decay of 10^*−*4^, gradient clipping at norm 1.0, and dropout of 0.1. A linear warmup over the first 10% of optimization steps was followed by cosine learning-rate decay. The ESM-2 backbone was frozen by default; only the projection, memory, Pairformer, and prediction head were optimized. To accommodate variation in sequence length, gradients were accumulated one example at a time with each loss divided by the batch size, which is equivalent to a batched gradient at lower peak memory.

### 3.5 Ablation models and statistical analysis

Three prediction heads were compared using identical frozen embeddings, training schedules and data splits. The *concatenation + MLP* baseline mean-pools each chain independently, concatenates the projected vectors and applies an MLP without token-level cross-chain interaction. The *cross-attention + MLP* baseline performs one ungated `MultiheadAttention` operation in which self-chain tokens query the raw partner tokens; the residual-updated self tokens are then mean-pooled and regressed by an MLP. The full SIMBA model instead compresses the partner into the 24-slot memory and refines the resulting self-token-memory pair map with row and column attention. Uncertainty intervals in the figures were estimated by bootstrap resampling of saved out-of-fold predictions. Controlled method comparisons used paired permutation tests on the same evaluation rows.

## 4 Datasets and Evaluation Protocols

### 4.1 Absolute binding affinity (Δ*G*)

The absolute-affinity experiments used SKEMPI2 (Jankauskaitė et al., 2019) for training, the Kastritis-lineage benchmark (Kastritis et al., 2011) for external evaluation, and a combined pool of expanded SKEMPI2, the Kastritis-lineage benchmark, and ATLAS TCR:pMHC data (Borrman et al., 2017) for architecture ablation. Binding free energies were calculated as Δ*G* = *RT* ln(*K*_*d*_) (Jankauskaitė et al., 2019; Kastritis et al., 2011) using *R* = 1.987204*×*10^*−*3^ kcal/(mol*·*K). SKEMPI2 temperatures were used in Kelvin when available, temperatures reported in degrees Celsius were converted by adding 273.15, and the precomputed ATLAS Δ*G*_kcal/mol_ values were retained.

SKEMPI 1.1 (superseded by SKEMPI2) and PDBbind (licensed access) (Guo and Yamaguchi, 2022) were not used. Figure 2 summarizes label distributions and dataset sizes.

**Figure 2:**
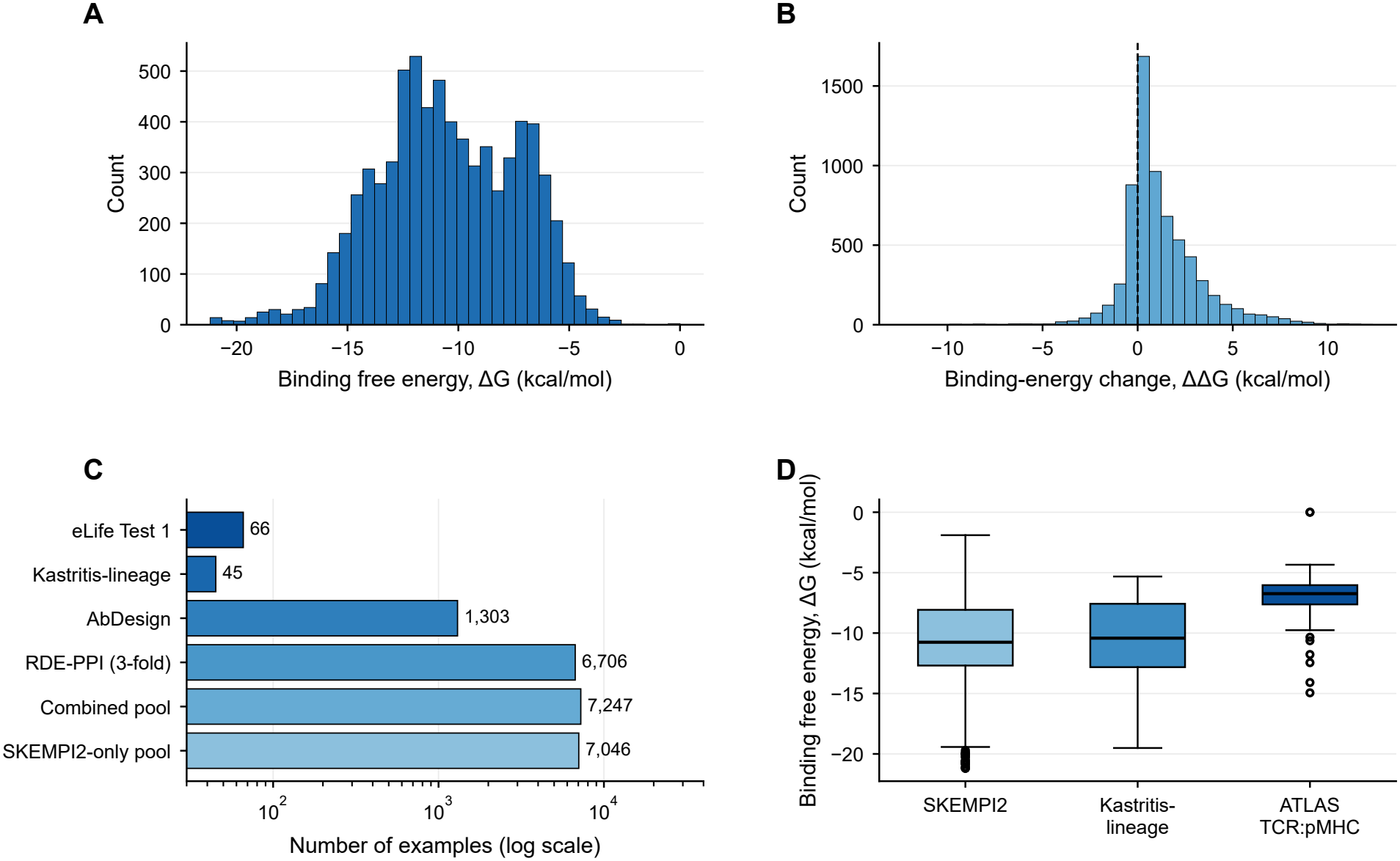
Dataset characteristics. (A) Distribution of absolute binding free energy (Δ*G*) in the combined general-PPI pool. (B) Distribution of mutation-induced binding-energy changes (ΔΔ*G*) in the reproduced RDE-PPI dataset; the dashed line marks zero. (C) Numbers of measurements in the datasets used in this study, shown on a logarithmic scale. (D) Distribution of Δ*G* by source within the combined pool, illustrating differences among SKEMPI2, the Kastritis-lineage benchmark, and ATLAS TCR:pMHC measurements.

### 4.2 Mutation-effect prediction (ΔΔ*G*)

#### RDE-PPI

The RDE-PPI dataset (Luo et al., 2023) contains 6,706 rows from 343 complexes. Preprocessing followed the published protocol using the `Mutation(s)_cleaned` field, a fixed temperature of 298.15 K, and the exclusion of complex `1KBH`.

#### AbDesign

The AbDesign benchmark (Janusz et al., 2025) contains 1,303 rows: 658 native ELISA mutant-to-wildtype ratio measurements, 377 SKEMPI2-subset rows, and 268 AB-Bind-subset rows (Sirin et al., 2016). Under the published zero-shot protocol, training uses SKEMPI2 and AB-Bind rows whose sequence clusters do not overlap the 47 AbDesign complexes; all AbDesign measurements remain held out for evaluation.

### 4.3 Split protocols

The large ablation pool was evaluated using five-fold cross-validation under three splitting protocols. In all cases, every measurement associated with a given complex was assigned to the same fold.

#### Complex split

Complex identifiers were shuffled using a fixed seed and assigned to folds. Near-identical complexes could therefore occur in different folds.

#### Sequence-similarity split

Complexes were clustered by *k*-mer (*k* = 5) Jaccard similarity (threshold 0.5, greedy single-linkage), an alignment-free sequence-comparison strategy (Ondov et al., 2016), over their full self+partner sequence content, and folds were assigned by cluster, ensuring that near-duplicate or homologous complexes remained within the same fold.

#### Cold-target split

The same clustering procedure was applied to the *partner* sequence alone, so every occurrence of a given binding target - e.g. the same antigen bound by several different antibodies, or the same MHC bound by several different TCRs - lands in exactly one fold. This protocol evaluates generalization to partner sequences absent from the training folds.

#### Reproducibility

All split and exclusion rules were deterministic and seeded (the MINT-protocol evaluation used seed 2023, Section 5.3); Kastritis-lineage test complexes were removed from training by exact identifier (Section 5.2).

## 5 Results

We first test whether the proposed interaction architecture generalizes across increasingly stringent data partitions. We then evaluate absolute affinity, followed by mutation-induced affinity changes, using existing benchmark protocols.

### 5.1 Interface-memory refinement improves generalization across split protocols

SIMBA was evaluated against two standard baselines-concatenation + MLP and cross-attention + MLP-under three strict generalisation protocols: random-complex, sequence-similarity, and cold-target splits. Across these splits, SIMBA achieved the highest Pearson and Spearman correlations and the lowest RMSE as shown in Figure 3A-C. The improvement was consistent across all three regimes: pooled out-of-fold Pearson correlation reached 0.681 under the random-complex split, 0.585 under sequence clustering and 0.651 when entire partner targets were held out. In each case, fixed-memory pairwise refinement outperformed both concatenation and a direct attention pass over raw partner tokens.

**Figure 3:**
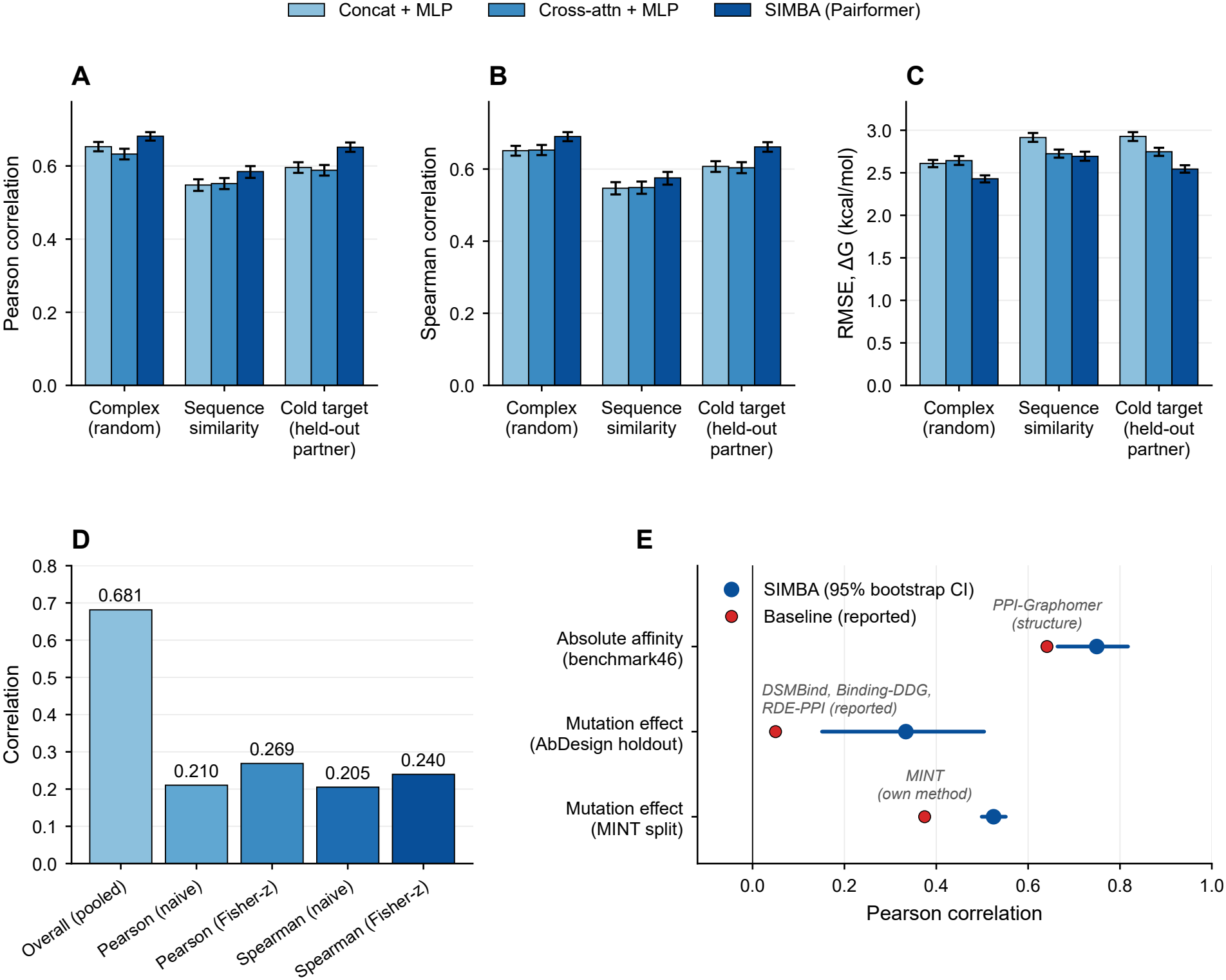
Architecture performance and statistical summary. The combined general-PPI pool contains 7,247 measurements from 541 complexes, and architecture metrics use pooled five-fold out-of-fold predictions with 95% bootstrap confidence intervals. (A) Pearson correlation across split protocols. (B) Spearman correlation. (C) Root-mean-square error (RMSE). (D) Pooled and within-target correlations under the complex split; within-target estimates are shown as naive means and after Fisher-*z* correction. (E) Comparisons between SIMBA estimates and existing benchmark methods and reported or reproduced baselines.

The sequence-similarity split reduced performance for every architecture, showing that random complex partitioning retains exploitable family-level relatedness. Importantly, the advantage of SIMBA persisted after this relatedness was controlled and was largest relative to direct cross-attention under cold-target evaluation. Direct attention alone was not uniformly beneficial: it marginally exceeded independent pooling on the random and sequence-clustered splits but fell below it when partner targets were unseen. The memory bottleneck and pair-map refinement therefore appear to stabilize partner conditioning beyond what is obtained from a single attention operation.

Pooled performance also exceeded the ability to rank variants within an individual target. Under the complex split, the overall Pearson correlation was 0.681, whereas the Fisher-*z*-corrected mean within-target correlation was 0.269 across 231 targets with at least five measurements (Fisher, 1915), as shown in Figure 3D. Thus, part of the pooled signal arises from distinguishing baseline affinities among complexes. Nevertheless, the positive within-target correlation demonstrates that the model also captures variant-level ordering, while identifying within-target prediction as the principal remaining performance gap. The same architecture ordering was also recovered on the SKEMPI2-only pool.

### 5.2 SIMBA improves absolute binding-affinity prediction

On the Kastritis-lineage benchmark, SIMBA achieved a mean Pearson correlation of 0.788 *±* 0.008 across three seeds, exceeding the reported PPI-Graphomer result of 0.641 (Xie et al., 2025), as shown in Figure 3E. The out-of-fold predictions followed the observed affinity range across the combined pool, although the regression contracted the extremes of the experimental distribution, as demonstrated in Figure 4A. All benchmark complexes were removed from the SKEMPI2 wildtype training pool by exact identifier. Sequence clustering identified six test complexes with an analogous training entry at the prespecified Jaccard threshold. Removing these complexes left the pooled three-seed correlation essentially unchanged (0.754 versus 0.749 before exclusion), and the number of detected analogs varied smoothly as the clustering threshold was changed. These controls indicate that the absolute-affinity improvement is not driven by the small set of sequence-related complexes.

**Figure 4:**
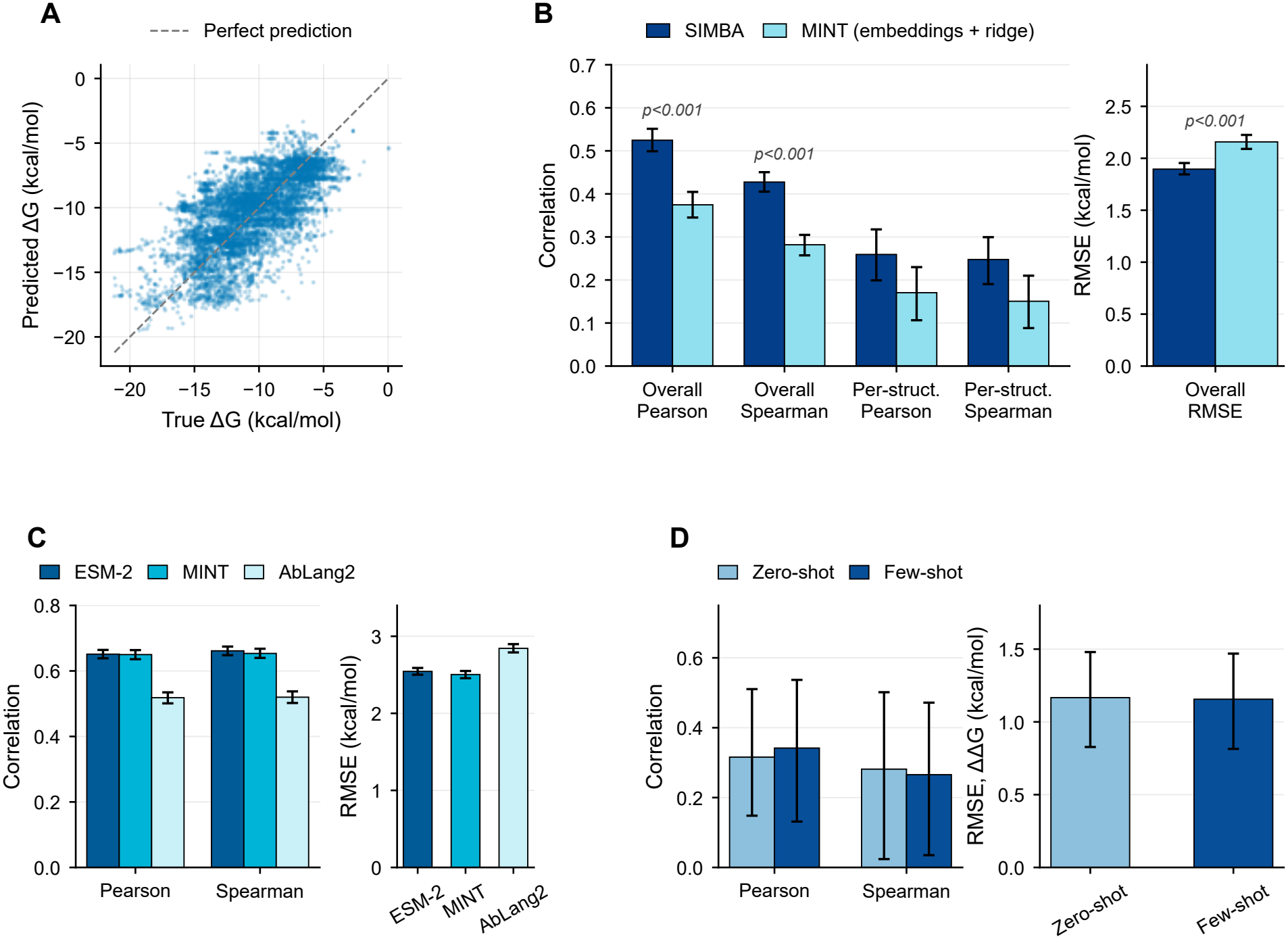
Predictive accuracy, backbone choice and transfer. (A) Predicted versus observed Δ*G* for pooled five-fold out-of-fold predictions on the combined pool under the complex split. (B) Comparison of SIMBA with the released MINT SKEMPI readout using identical rows and folds. Error bars denote 95% bootstrap confidence intervals; *p*-values were obtained by paired permutation tests. (C) Frozen-backbone comparison under the cold-target split. (D) Zero-shot and few-shot generalization to non-overlapping complexes.

### 5.3 SIMBA improves over mutation-effect prediction

On the native AbDesign antibody holdout, SIMBA retained positive per-complex Pearson and Spearman correlations across seeds, whereas the structure-based and geometry-informed methods evaluated by AbDesign were reported to approach zero correlation (Janusz et al., 2025) under the same zero-shot setting, as shown in Figure 3E. This result indicates that sequence-only partner conditioning transfers to an experimentally measured antibody landscape without access to a complex structure. For the controlled MINT comparison, both methods were evaluated on the same 6,706 SKEMPI rows and deterministic three-fold complex split. SIMBA achieved overall Pearson/Spearman correlations of 0.528*/*0.435, compared with 0.375*/*0.282 for the released MINT ridge readout (Ullanat et al., 2026) as shown in Figure 4B. Paired permutation tests gave *p <* 0.001 for the Pearson, Spearman and RMSE differences. Because this comparison changes both the pretrained representation and the prediction head, it evaluates complete pipelines; the factorial control in Section 6 separates these contributions.

### 5.4 Pairformer refinement transfers across frozen backbones

Under cold-target evaluation, ESM-2-650M and MINT produced similar performance when inserted into the same Pairformer architecture (Ullanat et al., 2026), whereas the antibody-specific AbLang2 backbone was less effective on the predominantly non-antibody pool, as shown in Figure 4C. This result shows that interaction-aware pretraining can provide competitive frozen representations, but that the benefit depends on alignment between the pretraining domain and the evaluation set.

### 5.5 Zero-shot and few-shot generalization

Dataset-overlap analysis showed that 24 of 32 AB-Bind, 110 of 112 ProtAttBA S1131, and 118 of 120 GeoPPI M1707 complexes (Liu et al., 2021) were in the combined training pool. The largest non-overlapping subset was six complexes (94 measurements) from the ProtAttBA AB1101 benchmark: four held out for evaluation and two (`3K2M`, `HM_3BN9`) as a support pool.

Without ΔΔ*G* fine-tuning, the checkpoint trained on absolute-affinity data achieved Pearson and Spearman correlations of 0.316 and 0.281 (RMSE 1.167) on a 79-row held-out subset from the four evaluation complexes (Figure 4D). ProtAttBA reports 0.531*/*0.595 after in-distribution training (Liu et al., 2025), although these protocols are not directly comparable. Providing one example from each of the two support complexes and fine-tuning for 15 epochs shifted these to a Pearson correlation of 0.342, a Spearman correlation of 0.266, and an RMSE of 1.156. All three changes are well within each metric’s 95% bootstrap confidence interval on this 79-row set (e.g., Pearson: [0.149, 0.511] zero-shot versus [0.125, 0.537] few-shot).

## 6 Robustness Controls Support the Architectural choice of SIMBA

Figure 5 reports five experiments designed to separate architectural effects from implementation choices and to test assumptions not addressed by the primary benchmarks.

**Figure 5:**
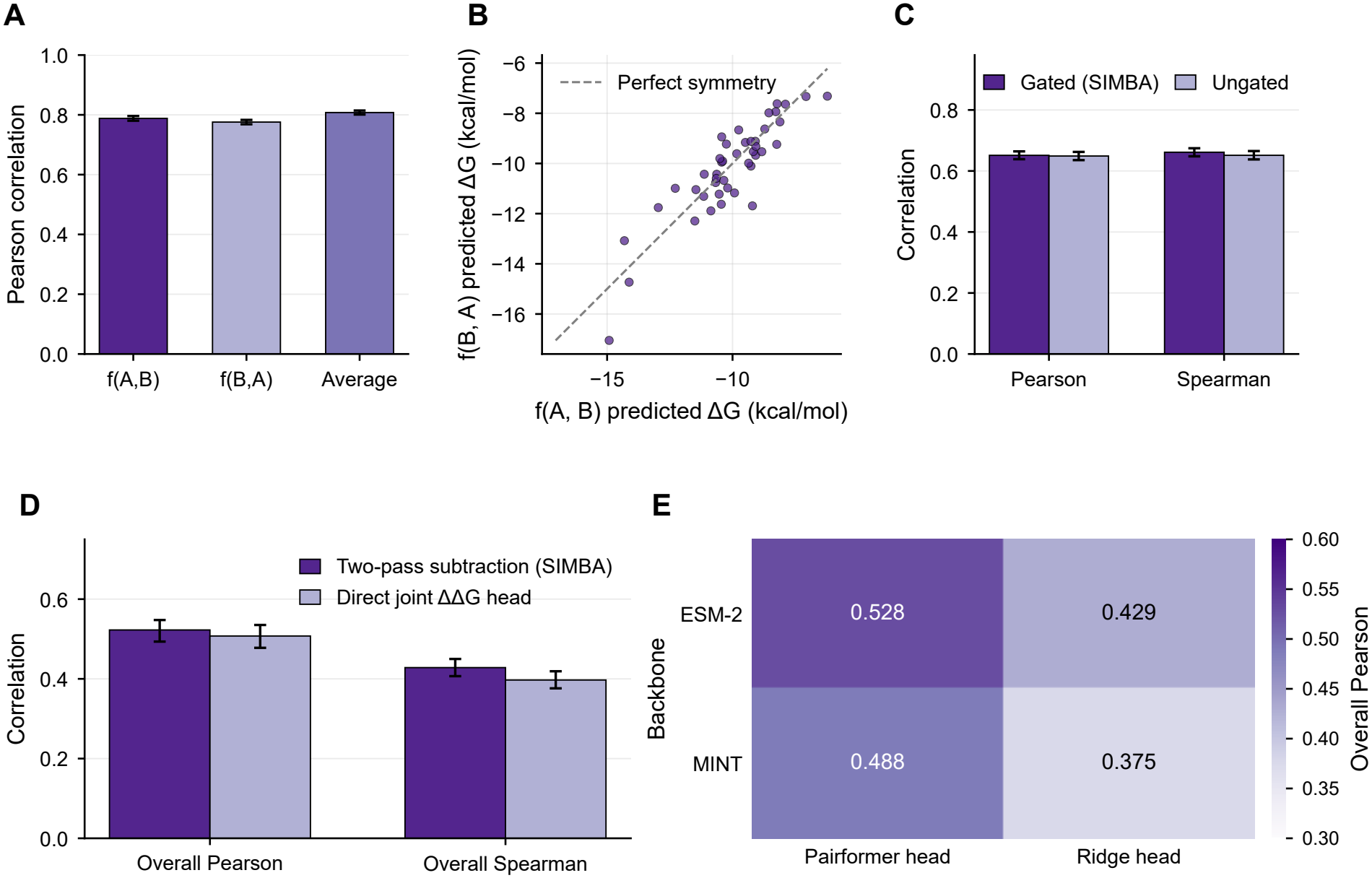
Additional robustness and design controls. (A) Pearson correlation for the reported chain order *f* (*A, B*), the swapped order *f* (*B, A*), and their post-hoc average on the Kastritis-lineage benchmark. Error bars show 95% bootstrap confidence intervals. (B) Predicted Δ*G* values under the two chain orders; the dashed line denotes perfect symmetry. (C) Gated and ungated Pairformer-lite refinement, evaluated by Pearson and Spearman correlation. (D) Proposed two-pass energy subtraction compared with a direct joint ΔΔ*G* head under the deterministic SKEMPI protocol. (E) Factorial comparison of ESM-2 and MINT backbones with Pairformer and ridge heads; cells report overall Pearson correlation.

### Chain-order sensitivity

SIMBA assigns different computational roles to the self and partner chains, absolute-affinity predictions are not symmetric by construction. Reversing the chain order on the Kastritis-lineage benchmark produced a correlation close to the reported *f* (*A, B*) result, and averaging *f* (*A, B*) with *f* (*B, A*) modestly improved performance (Figure 5A), and predictions in the two orientations stayed close to perfect symmetry (Figure 5B). The asymmetry is thus measurable but does not materially affect accuracy.

### Effect of gating

Removing Flamingo’s gated residual mechanism from the Pairformer-lite row and column updates produced only small changes in Pearson and Spearman correlation (Figure 5C); gating is retained as a stable parameterization, not claimed as a primary source of improvement.

### Two-pass mutation scoring

A direct joint ΔΔ*G* head was trained under the same deterministic SKEMPI protocol and compared with the proposed two-pass energy subtraction. The two-pass formulation achieved higher overall Pearson and Spearman correlations (Figure 5D), supporting the use of a shared energy function for wildtype and mutant complexes.

### Backbone and head contributions

A 2 *×* 2 factorial comparison crossed ESM-2 and MINT backbones with Pairformer and ridge heads (Figure 5E). With ESM-2, Pearson correlation was 0.528 for the Pairformer head and 0.429 for ridge; with MINT, the corresponding values were 0.488 and 0.375. The Pairformer head therefore improved both backbones, while ESM-2 also improved both readouts. The main MINT comparison consequently reflects contributions from both representation quality and prediction-head capacity.

### Pairformer-lite depth does not affect accuracy; one layer suffices

The depth of the Pairformer-lite refinement block was first selected on a single-seed ablation on the 50-complex `prott_test1` development set, which gave Pearson correlations of 0.755, 0.683 and 0.636 for one, two and three layers. Because that evidence rests on one seed and a very small test set, we repeated the comparison on the large cold-target pool (7,247 measurements, 541 complexes; three seeds, identical folds). There, one, two and three layers reach pooled Pearson correlations of 0.654 *±* 0.008, 0.656 *±* 0.005 and 0.659 *±* 0.006 (mean *±* s.d.), differences well within seed-to-seed variation. We therefore do not claim that additional refinement hurts: the monotone decline on the development set was not reproduced and is best attributed to noise in a 50-complex evaluation.

Extra depth is thus unnecessary rather than harmful: the *L*_*s*_ *×* 24 pair map is already contextualised by the frozen ESM-2 encoder and the memory write, and one row-then-column pass lets every self position see every memory slot and vice versa. All experiments use one Pairformer-lite layer, the cheapest setting that matches deeper variants.

### 6.1 Ablation of the interface memory

To separate the contribution of the 24-slot memory from that of the Pairformer-lite block and the ESM-2 representation, we compare, on the cold-target split of the combined pool (identical folds, training schedule and three seeds for every row): (i) **no memory**, in which the same Pairformer-lite block runs on the full *L*_*s*_ *× L*_*p*_ pair map built from raw projected tokens (each chain subsampled to at most 256 (self) and 128 (partner) tokens to fit in GPU memory); (ii) **memory only**, in which the 24-slot memory is read out by a single learned query with no Pairformer-lite block; (iii) the proposed memory plus Pairformer-lite; and (iv) a sweep over the number of slots. The effect of the ESM-2 representation is isolated by the backbone comparison in Section 6, and the concatenation and cross-attention baselines (Section 5.1) remove both the memory and the Pairformer-lite block.

Pooled out-of-fold Pearson correlations (mean *±* s.d. over three seeds) show that the Pairformer-lite block is the dominant component: removing it while keeping the memory lowers Pearson from 0.654 *±* 0.008 to 0.551 *±* 0.028. The memory itself does not raise accuracy. Replacing it with the full self-by-partner map gives 0.668 *±* 0.002, slightly above SIMBA (0.654 *±* 0.008), and the number of slots has little effect (0.654–0.663 for *M* = 8, 16, 24 and 32). The no-memory variant must subsample both chains to fit in GPU memory and its cost grows with partner length, whereas the memory keeps cost fixed. We therefore regard the memory as an efficiency and partner-conditioning mechanism that matches full-map accuracy within about 0.014 Pearson, not as a source of accuracy gains.

## 7 SIMBA supports explainability and shows Residue Attributions Recover Interfaces

### 7.1 Residue attributions align with structural interfaces

To assess whether sequence-level attributions coincide with physical binding interfaces, Integrated Gradients (Sundararajan et al., 2017) was applied to the frozen ESM-2 embedding input of the trainable model using a zero-vector baseline and 64 integration steps. Attribution vectors were reduced to one scalar per residue using the L2 norm. This procedure attributes the behavior of the trainable prediction layers without propagating through the frozen 650-million-parameter backbone. For diagnostic comparison, the distance from each residue’s C*α* atom to the nearest partner-chain C*α* atom was calculated from the experimental structure. These coordinates were not provided to the model.

The analysis is illustrated with two representative complexes, both represented in training: 1CSE (eglin c-subtilisin) and 3BTD (trypsin-BPTI). Complex identities were verified against RCSB entry titles, and published interface or hotspot annotations were used only as external validation references (Bode et al., 1986; Kreienkamp et al., 2013). Across these systems, residues prioritized by the model overlapped experimentally defined binding interfaces on both interaction partners. Figure 6 shows representative examples in which the sequence-derived attribution map recovers residues located at the crystallographic contact surface.

**Figure 6:**
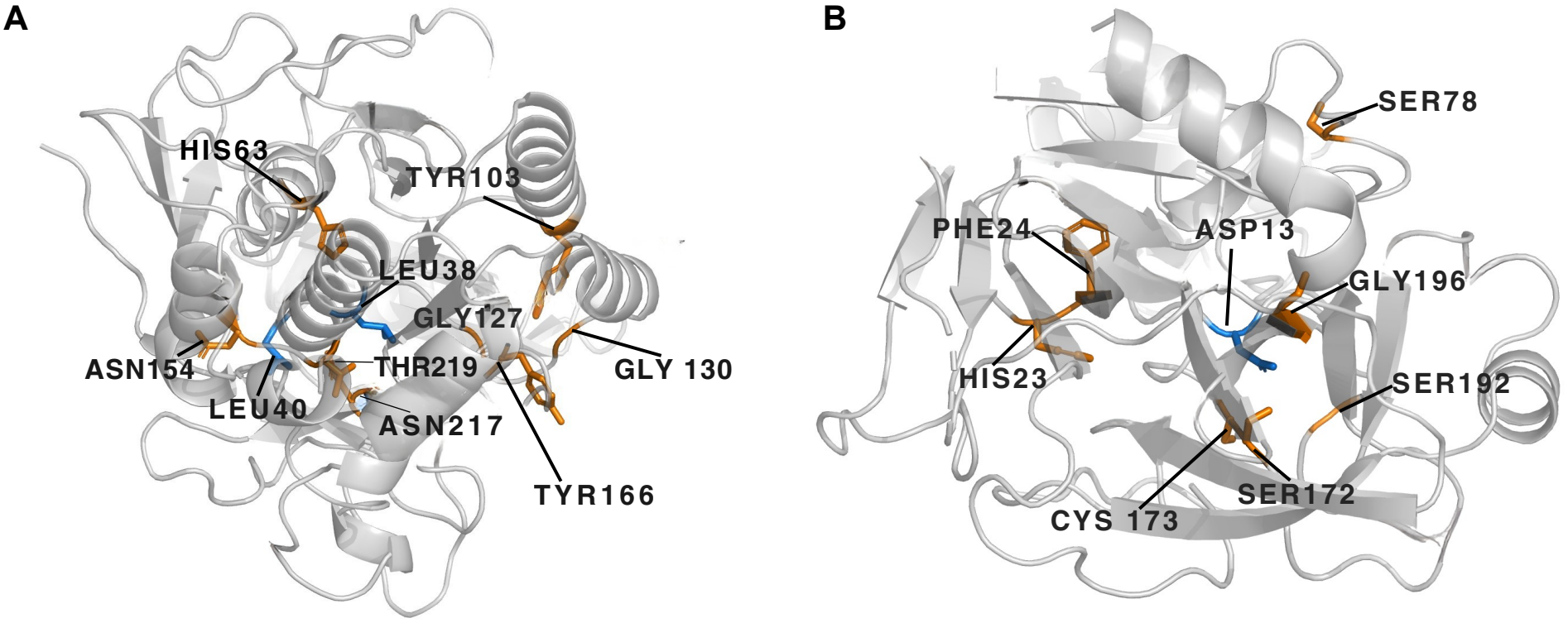
Representative agreement between sequence-derived residue attributions and crystallographic protein-protein interfaces. (A) 1CSE (eglin c-subtilisin). (B) 3BTD (trypsin-BPTI). Highlighted residues are prioritized by SIMBA and lie within the experimentally defined interface; blue and orange distinguish the two interaction partners. Structural coordinates were used only for visualization and validation.

These maps indicate that a model trained only on sequences and affinity labels can learn residue-level signals that correspond to contact regions; we read them as evidence of interface-relevant information, not as a structural reconstruction or exhaustive hotspot annotation.

## 8 Conclusion and Discussion

We introduced SIMBA, a sequence-based framework for predicting absolute binding affinity and mutation-induced affinity changes through a shared energy model. By compressing one binding partner into a fixed-size interface memory and refining residue-memory interactions with a lightweight Pairformer, SIMBA provides explicit partner conditioning without structural coordinates, predicted poses, or mutation-specific machinery. It outperformed standard baselines under random-complex, sequence-similarity, and cold-target evaluation and compared favorably with existing methods. The ablations show that the gain comes mainly from pretrained sequence representations and Pairformer refinement, with the memory matching full-map accuracy at fixed cost. The residue-attribution examples indicate that the learned representation contains interface-relevant signals, although SIMBA is not intended to reconstruct three-dimensional structures. As with current affinity datasets, within-target variant ranking and evaluation on fully family-separated complexes are less extensively supported than pooled prediction. Future work can use larger target-specific datasets with alignment- or domain-aware splits, explicitly symmetrize chain ordering, characterize error cancellation in two-pass ΔΔ*G* prediction, and add optional structural evidence while retaining the sequence-only pathway for antibody engineering (Singh et al., 2026a; Krishna et al., 2026) and protein design.

## Data Availability Statement

All data used in this study are publicly available: SKEMPI 2.0 (https://life.bsc.es/pid/skempi2), AB-Bind (https://github.com/sarahsirin/AB-Bind-Database), the Kastritis-lineage Corrected Benchmark 1.0 (Apache-2.0; https://github.com/haddocking/binding-affinity-benchmark), ATLAS TCR:pMHC (https://atlas.ibbr.umd.edu/web/downloads.html), AbDesign (free registration; https://naturalantibody.com/ab-design/), and the ProtAttBA splits and predictions (https://github.com/code4luck/ProtAttBA). The RDE-PPI split was reproduced from SKEMPI 2.0 following its published protocol (Luo et al., 2023) (https://github.com/luost26/RDE-PPI); the MINT model and checkpoint are at https://github.com/VarunUllanat/mint.

Code, data-processing scripts, and trained checkpoints for **SIMBA** are available at https://github.com/harshitsinghsnu/SIMBA.

